# Genetic mapping in sexual planarians identifies TRIP12 as a regulator of body size through intestinal metabolism and EGF signaling

**DOI:** 10.64898/2026.12.08.772293

**Authors:** Xinghua Li, Kazuki Hachiya, Xiaoting Dai, Madeline Dawson, Alexander Kesin, Clarice Chui, Emily Warda, Longhua Guo

## Abstract

Planarians are a leading model for regeneration, but no planarian trait has been genetically mapped. Here we cross two sexual *Schmidtea mediterranea* strains that differ in maximal body size, build a high-resolution linkage map from a three-generation population, and map quantitative trait loci for body length. The mapping identifies *trip12*, which encodes a HECT E3 ubiquitin ligase, as a regulator of body size; the smaller parental strain is heterozygous for natural loss-of-function mutations in this gene. Gene *trip12* is broadly expressed, with highest levels in the intestine and reproductive system. Its knockdown by RNAi increases stem cell proliferation yet impairs regeneration and limits body size, recalling the developmental delay of patients with TRIP12 haploinsufficiency. Knockdown also lowers expression of intestinal digestive enzymes and of *egf-5*, that is expressed at low levels in stem cells. Knockdown of *egf-5* itself reduces body size. These results establish quantitative trait mapping as an effective strategy in sexual planarians and suggest that TRIP12 regulates body size through stem cells, EGF signaling, and intestinal metabolism.

## Introduction

Genetic mapping of quantitative trait loci (QTL) identifies genes that contribute to a trait without requiring a prior hypothesis about which genes matter. It links variation in a complex phenotype to genomic regions by testing whether genetic markers and trait values co-segregate in a cross of defined parentage^1,2^. Most traits relevant to disease are polygenic, and QTL mapping resolves them into discrete genetic components^3,4^. Model organisms have been central to this approach, because crosses of yeast, fly and inbred mouse strains yield large numbers of genetically defined individuals raised in a controlled environment^5,6^. Mapping populations in these systems have identified loci and candidate genes for metabolic, cardiovascular, autoimmune and neurological disorders, and many of these loci have counterparts in human genome-wide association studies^7,8^. The approach has one requirement: the organism must be crossed, and its progeny genotyped and scored. Many organisms with unusual biology have therefore never been studied this way.

The planarian *Schmidtea mediterranea* is one of them. It is a leading model for adult stem cells and regeneration^9–12^. A planarian can rebuild an entire animal, including a functional brain and reproductive system, from a tiny fragment. This capacity rests on the neoblasts, an abundant and continuously dividing population of adult stem cells. A single transplanted neoblast can rescue a lethally irradiated host^13,14^, and single-cell atlases now describe the transcriptomes of nearly all planarian cell types^15,16^.

*S. mediterranea* exists as two biotypes. Asexual animals never develop reproductive organs and propagate by transverse fission followed by regeneration^17^. Sexual animals are cross-fertilizing hermaphrodites^9,18^. They specify germ cells after embryogenesis, build testes, ovaries and accessory reproductive organs as they grow, and lay egg capsules in which embryos develop^19–21^. Most planarian research has used a clonal asexual line, which is easy to expand and genetically uniform. Without germ cells and meiosis, however, alleles do not segregate, and a trait cannot be mapped.

Planarians are also emerging as a long-lived model for aging and rejuvenation^22,23^. Asexual animals maintain their telomeres somatically and are thought to escape aging^24–26^. Iglesias et al. showed that planarian adult stem cells have the longest telomeres and that starvation enriches for stem cells with the longest telomeres through mTOR signaling^27^. Sexual planarians do age: within 18 months of birth, they show altered tissue architecture, impaired fertility and motility, and increased oxidative stress. Their heads lose neurons and muscle and gain glia, while the pluripotent stem cells change little^23^. They develop ectopic eyes^23,28^ and ovaries^29^. Amputation followed by regeneration reverses these changes, in tissues both near and far from the wound^23,30^.

Genetic tools for planarians are limited, and the functional toolkit rests almost entirely on RNA interference. Injected double-stranded RNA was shown to silence genes in 1999^31^. The finding that animals fed bacteria expressing dsRNA silence the matching transcript^32^ made knockdown cheap and scalable enough to drive a screen of more than a thousand genes^33^. What the field still cannot do is put DNA into the genome. Transgene expression has been achieved only transiently, by transfecting mRNA or plasmid into somatic cells^34^, and a recent study traced part of the failure to innate immune components that repress introduced templates^35^. RNAi also tests only the genes an investigator chooses. It lowers transcript abundance for a limited time and does not produce a heritable allele. No current method examines the natural variation that shapes a planarian trait.

The sexual biotype of *S. mediterranea* offers such an opportunity, because it has gametes and meiosis. Sexual animals can be crossed and inbred in the laboratory, and a systematic test of Mendelian segregation established the species as genetically tractable^18,36^. Genome assembly, long hindered by repeats and heterozygosity, has also caught up. Chromosome-scale and haplotype-phased assemblies now exist for the sexual and asexual strains^36–38^. A linkage map from a sexual cross was used to anchor the first chromosome-scale assembly, and it revealed that recombination is suppressed across chromosome 1 while the other three chromosomes recombine^36^. Sexual strains from different wild populations are cross-fertile and differ at many sites across the genome^18,36^. The ingredients for forward genetics are therefore in place. Among flatworms, however, linkage mapping of a trait has been reported only in the parasitic schistosomes^39,40^, and no trait has been mapped in a planarian.

Body size is a natural first trait. It is the classic quantitative trait: thousands of common variants influence human height^41,42^, and a single IGF1 allele is a major determinant of small size in dogs^43^. In most animals a developmental program fixes adult stature. Planarian size stays plastic. Animals grow when fed and shrink when starved, mainly by changing cell number, which is set by the balance between neoblast output and cell death^44–46^. Asexual animals fission in a size-dependent manner, which caps their length^17^. Sexual animals do not fission but also reach a maximal body size after sexual maturity^23^. With sustained feeding, their body size then stays relatively stable^23^. RNAi of candidate genes has implicated insulin-like signaling and intestinal function in growth^47,48^. Each of these genes was chosen in advance. Which genes carry heritable variation in planarian body size is unknown.

Here, we carried out the first QTL mapping experiment in a planarian to study the genetic regulation of body size. We identified significant QTLs for body length and causative loss-of-function variants in *trip12*, which encodes a HECT E3 ubiquitin ligase previously studied in planarians only for its role in posterior regeneration^49^. We found that TRIP12 regulates planarian body size through intestinal metabolism, EGF signaling and stem cell dynamics.

## Results

### An F3 cross between genetically and phenotypically divergent strains

Strain S2F8b is a highly inbred strain of the S2 lineage and carries few heterozygous variants on chromosomes 2, 3 and 4^18,22,36^. Strain D5, a J/J animal, is infertile when mated with its own clones but fertile when mated with other strains, such as S2F8b^18,36^. Clonal propagation of strain D5 has therefore preserved heterozygosity on chromosomes 2, 3 and 4. An initial F2 cross was made by mating S2F8b to D5 and intercrossing the F1 progeny. The F2 population revealed reduced recombination on chromosome 1, owing to its balanced J/V haplotypes, and established linkage groups for chromosomes 2, 3 and 4^36^. The F2 population lacked the statistical power to detect QTLs. To increase mapping power, we intercrossed F2 animals to generate an F3 population (**Figure 1a**). We also increased the population size to 264 individuals. The F3 population carried significantly more recombination events than the F2 population.

**Figure 1.**
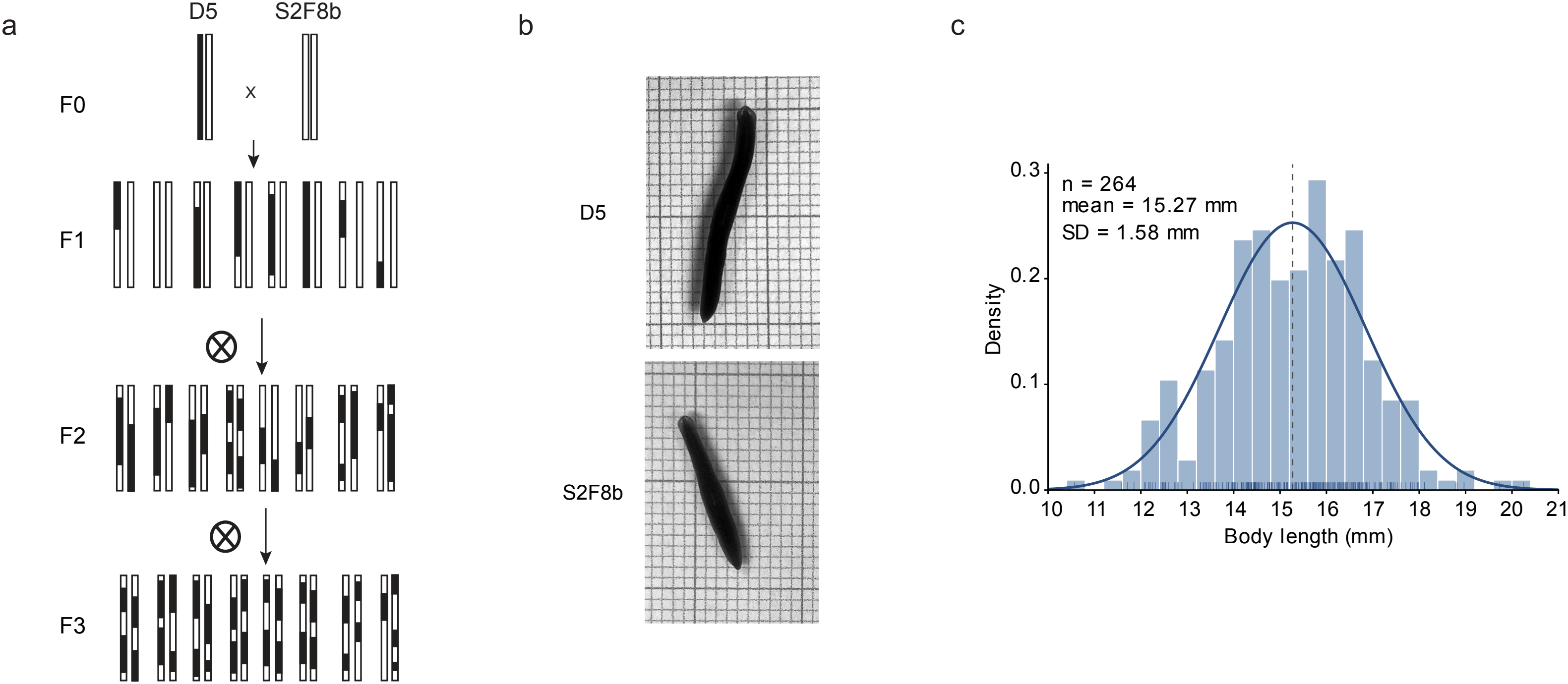
An F3 genetic cross in sexual *S. mediterranea*. **a** Design of the F3 population. D5 worms are highly heterozygous, and S2F8b worms are highly homozygous owing to inbreeding. **b** Representative worms of the D5 and S2F8b strains**. c** Distribution of body length in the F3 population. The x axis shows body length in millimeters; the y axis shows probability density.

At maximal body size, D5 animals are about 1.4 times as long as S2F8b animals (**Figure 1b**). To establish the F3 population, we collected hatchlings from F2 intercrosses during the first month and housed them together in one aquarium tank, so that all individuals experienced the same conditions. The animals were fed to excess twice a week, so that food was always left over. Two months after egg capsules first appeared in the tank, each animal was transferred to a 15-cm dish and imaged while it moved freely and was fully extended (**Figure 1b**). Egg capsules, food debris and animal fragments, if any, were removed from the tank after each feeding. This schedule ensured that most of the population had reached sexual maturity and maximal body size when imaged. After imaging, genomic DNA was extracted from each animal, and the F3 population was genotyped by restriction site-associated DNA sequencing (RAD-seq)^36,50^.

We wrote a Fiji script to measure the body length of the F3 animals automatically. To test its accuracy, we also measured 20 randomly selected worms by hand. Automatic and manual measurements were highly correlated (R = 0.99, p < 2.2 × 10^−16^) (**Extended Data Fig. 1**). Body length in the F3 population ranged from 10.57 to 20.25 mm and followed a normal distribution (**Figure 1c**), which is suitable for QTL mapping.

We resequenced the genomes of the two founder individuals, D5 and S2F8b, to define the variants that differ between the parents. We used this reference list to filter the F3 variants identified by RAD-seq, so that only reproducible, high-quality segregating variants were used in the mapping. Heterozygosity along the genome confirmed that the two strains carry different patterns of variation. D5 has low heterozygosity on chr1 and high heterozygosity on chr2, chr3 and chr4 (**Figure 2a**). S2F8b shows the opposite pattern: high heterozygosity on chr1 but low heterozygosity on chr2, chr3 and chr4 (**Figure 2b**). In total, 264 individuals had both body size measurements and high-quality genotypes and were retained for the analyses below.

**Figure 2.**
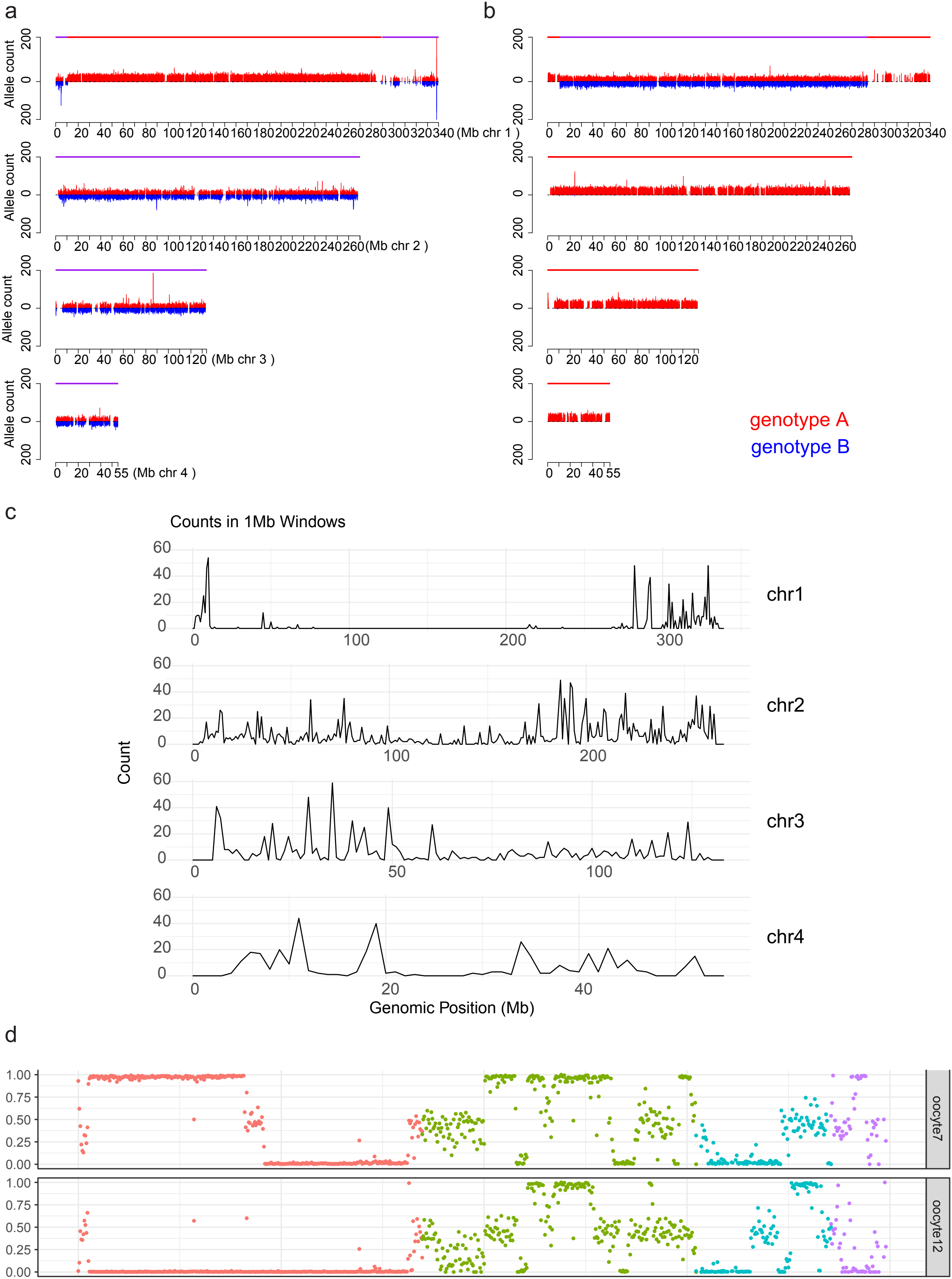
Recombination landscape and hotspot distribution. **a** Genotype distribution for D5. **b** Genotype distribution for S2F8b**. c** Distribution of crossovers along the planarian chromosomes. The y axis shows crossover counts in 1-Mb sliding windows. **d** Whole-genome sequencing of single oocytes reveals the distribution of recombination along the four chromosomes.

### Recombination hotspots on planarian chromosomes

Because the F3 population carries the most crossover events, we examined the recombination landscape of the four chromosomes in finer detail than before^36^. We combined the phased genome assembly^37^ with the high SNP density between the two strains and developed a method that measures the frequency of meiotic crossovers directly and captures recombination events at kilobase-scale resolution (**Figure 2c**). Overall, chr2 and chr3 have the highest recombination rates (**Figure 2c-d**).

We detected recombination at the ends of chromosome 1 (**Figure 2c**), which was missed in the F2 linkage map^36^ but is consistent with crossovers observed by microscopy during oocyte meiosis^36^ and with the PAR detected by single-oocyte sequencing^22^ (**Figure 2d, Extended Data Fig. 2**). Because chromosome 1 harbors three large inversions in its middle^36^, most of the chromosome showed no recombination events. We reanalyzed whole-genome sequencing data^18^ of single oocytes against the phased genome assembly^37^. This allowed us to visualize recombination events directly in each oocyte (**Figure 2d, Extended Data Fig. 2**). We detected one crossover in the middle of chr1 in 1 of the 13 oocytes. The inversions therefore do not completely block recombination, although crossovers of this type probably do not survive into the progeny.

The kilobase-scale crossover map allowed us to ask where recombination hotspots lie in the genome (**source data Figure 2c**). According to the genome annotation, 52.3% of crossovers occur in intergenic regions, 41.3% in introns, promoters and UTRs, and only 6.4% in exons (**Extended Data Fig. 3**).

### QTLs for body size

QTL mapping with R/qtl2 identified two significant loci (genome-wide significance, LOD > 5) for maximal body length (**Figure 3a, Extended Data Table 1**). The estimated heritability of body length was 0.36 ± 0.10, a moderate value similar to those reported for other morphological traits^51^. We predicted variant effects with SnpEff and identified seven candidate genes carrying high-impact mutations (**Extended Data Table 1**). Of these genes, *trip12* carries the most high-impact mutations: six in exon 11, including a 32-bp deletion that shifts the reading frame (**Figure 3b-e**). By Sanger sequencing (**Figure 3c**) and allele-specific PCR (**Figure 3d-e**), we validated the mutations in *trip12* and confirmed that D5 is homozygous for the reference alleles, whereas S2F8b is heterozygous, with one of its two haplotypes carrying the loss-of-function alleles (**Figure 3c-e**).

**Figure 3.**
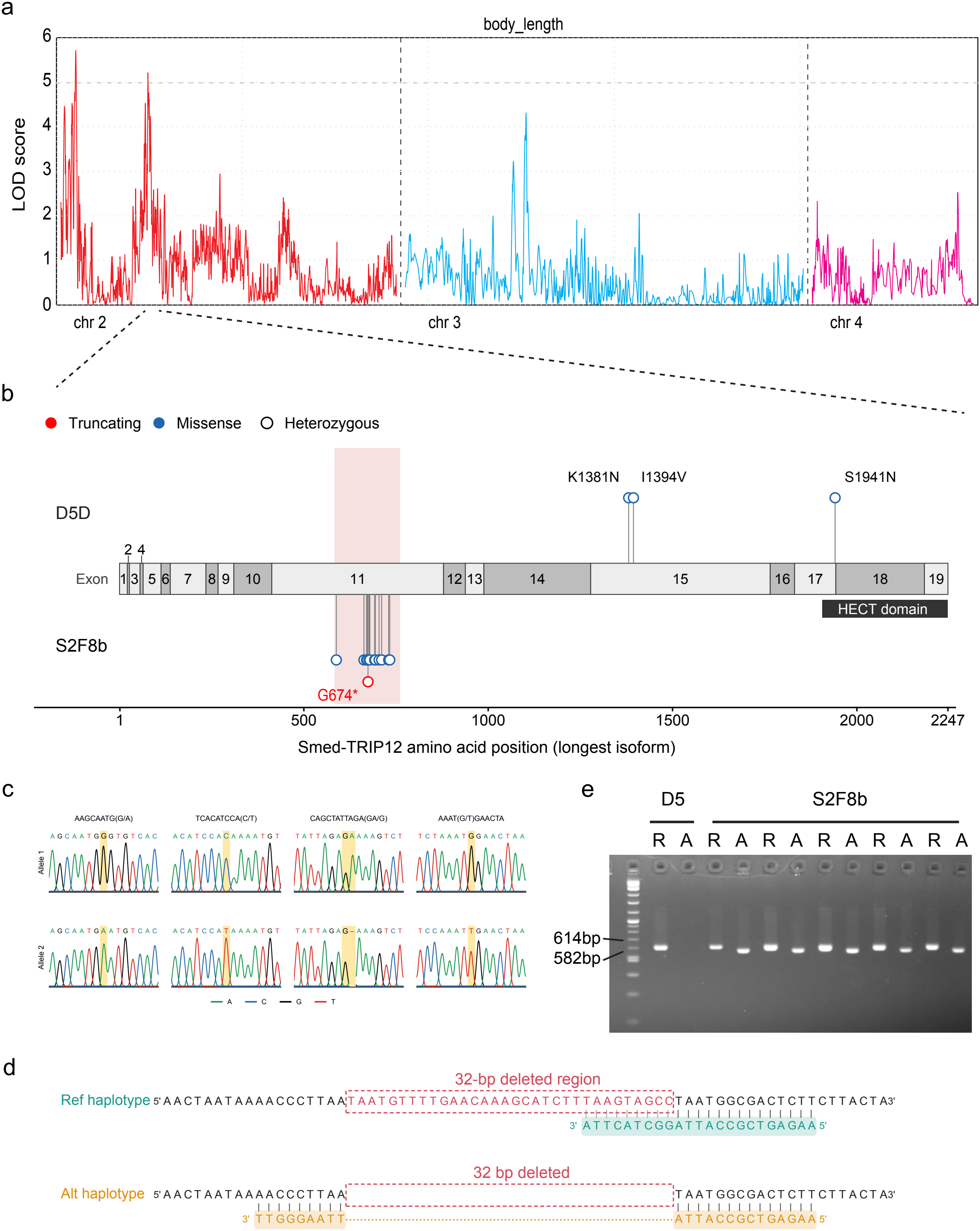
QTL mapping of body length and mutation validation. **a** Genome scan showing the LOD profile for body length. **b** Distribution of disruptive mutations along the *trip12* gene body. The disruptive variants lie in the 11th exon of *trip12,* the longest isoform (**Extended Data Table 3**). **c** Validation of the disruptive variants by Sanger sequencing. The upper row shows the sequence of the reference allele. The lower row shows the sequence of the alternate allele, which carries the disruptive variants. **d** Primer design for allele-specific PCR detecting the 32-bp deletion. The reference allele is 614 bp and the alternate allele is 582 bp. **e** Gel image of the alleles in D5 and 5 S2F8b individuals. R: reference allele. A: alternate allele.

### TRIP12 regulates planarian body size

To determine which of the candidate genes with high-impact mutations regulate body size, we knocked down each gene by feeding dsRNA to sexual hatchlings. After eight feedings over 4 weeks, *trip12(RNAi)* animals had grown significantly less than GFP controls (**Figure 4a-b**). After six more feedings over 3 weeks, control animals had grown further, reached full maturity and produced egg capsules, whereas *trip12(RNAi)* animals did not grow further and had reached their maximal body size (**Figure 4a-b**). The *trip12(RNAi)* animals produced no egg capsules, which suggests that RNAi knockdown is a stronger perturbation than the naturally occurring mutations in the fertile S2F8b strain.

**Figure 4.**
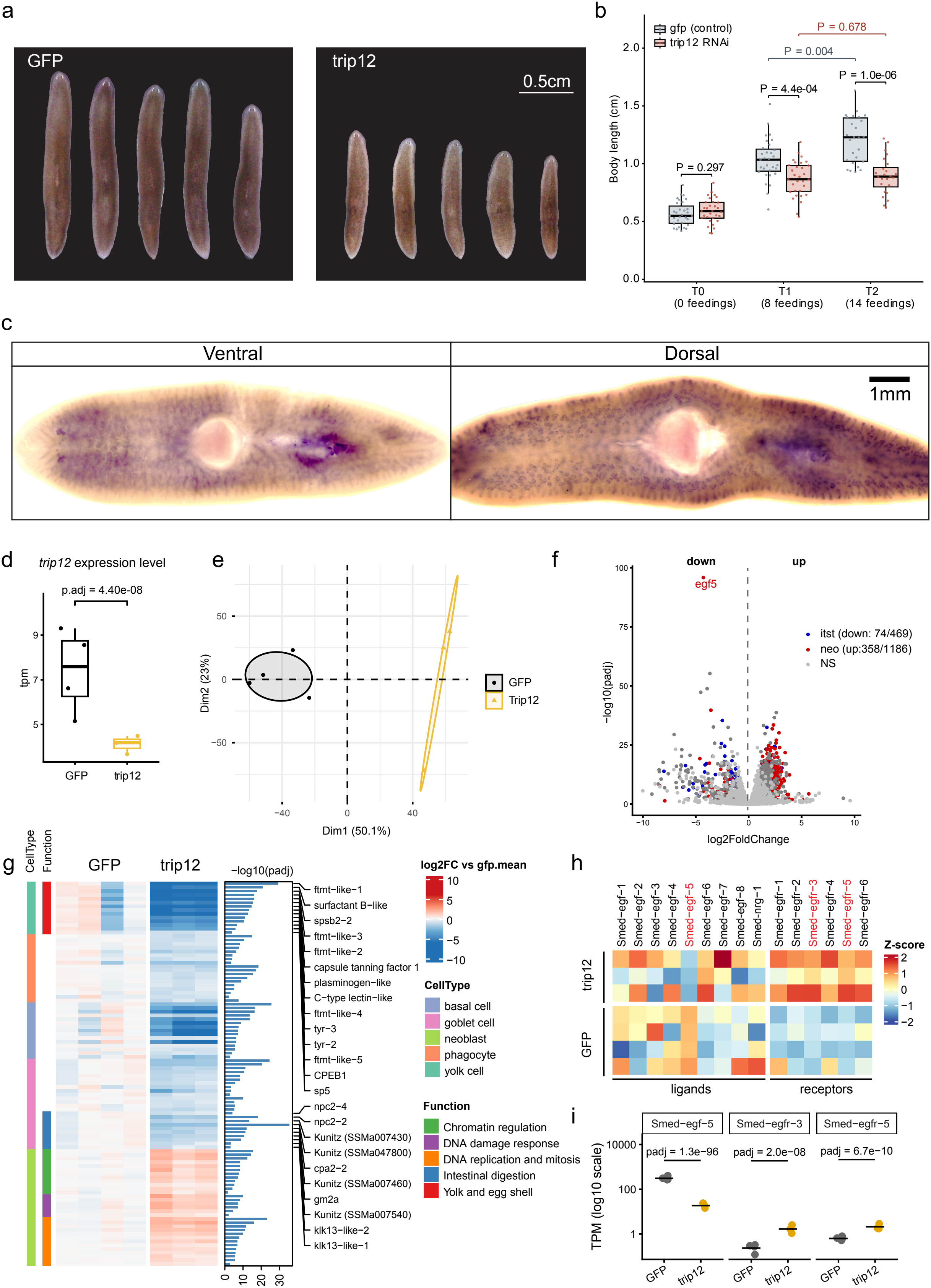
*trip12* knockdown reduces body growth and remodels intestinal, yolk, and neoblast gene expression. **a** Representative GFP control and *trip12(RNAi)* animals after 14 feedings. Scale bar, 0.5 cm. **b** Body length of control and *trip12(RNAi)* animals before RNAi (T0) and after 8 (T1) and 14 (T2) feedings. Student’s t-test. **c** Whole-mount colorimetric *in situ* hybridization of *trip12*, ventral (left) and dorsal (right) views. Scale bar, 1 mm. **d** *trip12* expression (TPM) in bulk RNA-seq. Two-sided Wald test, Benjamini-Hochberg (BH) correction. **e** Principal component analysis (PCA) of the top 5,000 highly variable genes. **f** Volcano plot of DEGs between control and *trip12(RNAi)* animals. Blue, intestine-enriched DEGs; red, neoblast-enriched DEGs; dark grey, other DEGs; light grey, genes not significantly changed. Negative Binomial Wald test, Benjamini-Hochberg (BH) correction. Significant DEG threshold: |log_2_FoldChange| > 1 and adjusted p-value < 0.05. **g** Heatmap of DEGs in yolk cells, intestinal cell types, and neoblasts, annotated by cell type and function. Colors show the log2 fold change of each sample relative to the GFP mean; the bar plot shows −log10 (adjusted p-value). **h** Heatmap of the expression of EGFR pathway genes in control and *trip12(RNAi)* animals. DEGs are shown in red. **i** Expression of *egf-5*, *egfr-3* and *egfr-5*. Lines show means. Negative Binomial Wald test, Benjamini-Hochberg (BH) correction. Box plots show the median (center line), 25^th^-75^th^ percentiles (box) and 1.5 x interquartile range (whiskers).

To understand how loss of TRIP12 reduces body size, we first asked where the gene is expressed and then sequenced whole-body RNA from control and *trip12(RNAi)* animals. The gene is expressed in many tissues, with the highest expression in the testes, ovaries and intestine (**Figure 4c**). For RNA sequencing, we selected the largest animals from each condition, so that the comparison was between animals at the most advanced stages of maturity (**Figure 4a**). As expected, *trip12* expression was significantly lower in *trip12(RNAi)* animals (**Figure 4d**). In principal component analysis, PC1 separated *trip12(RNAi)* animals from GFP controls (**Figure 4e**). DESeq2 identified 469 downregulated and 1,186 upregulated genes in *trip12(RNAi)* animals (FDR-adjusted p < 0.05 and |log2 fold change| > 1) (**Figure 4f**). The gene *egf-5*^52^ was the most significantly downregulated gene after *trip12* RNAi (**Figure 4f**). By examining the expression of these genes in single-cell RNA-seq data^23,53^, we found that the most affected tissues were the reproductive tissues (e.g., yolk cells and eggshell-related genes), the intestine (e.g., goblet cells, phagocytes and basal cells) and neoblasts (**Figure 4g**). This pattern suggests a loss of yolk cells and eggshell-related gene expression, a loss of intestinal gene expression or cell types, and an increase in neoblast proliferation (**Figure 4g**). Loss of *egf-5* expression led us to ask whether other components of the EGF signaling pathway are affected by *trip12* RNAi. Among the ligands, *egf-5* was the only one affected (**Figure 4h-i**). Among the receptors, *egfr-3* and *egfr-5* were modestly upregulated after loss of TRIP12 (**Figure 4h-i**). The receptor gene *egfr-3* is highly expressed in neoblasts and regulates asymmetric and symmetric stem cell division^54^. The increase in *egfr-3* expression may reflect increased neoblast proliferation after *trip12* RNAi.

### TRIP12 regulates body size through EGF signaling and stem cell activity

To test whether loss of *egf-5* expression mediates the small-body-size phenotype caused by loss of TRIP12, we performed *egf-5* RNAi in young hatchlings (**Figure 5a-b**). Five feedings of *egf-5* RNAi food over 5 weeks reduced body size, as in *trip12(RNAi)* animals (**Figure 5a-b**).

**Figure 5.**
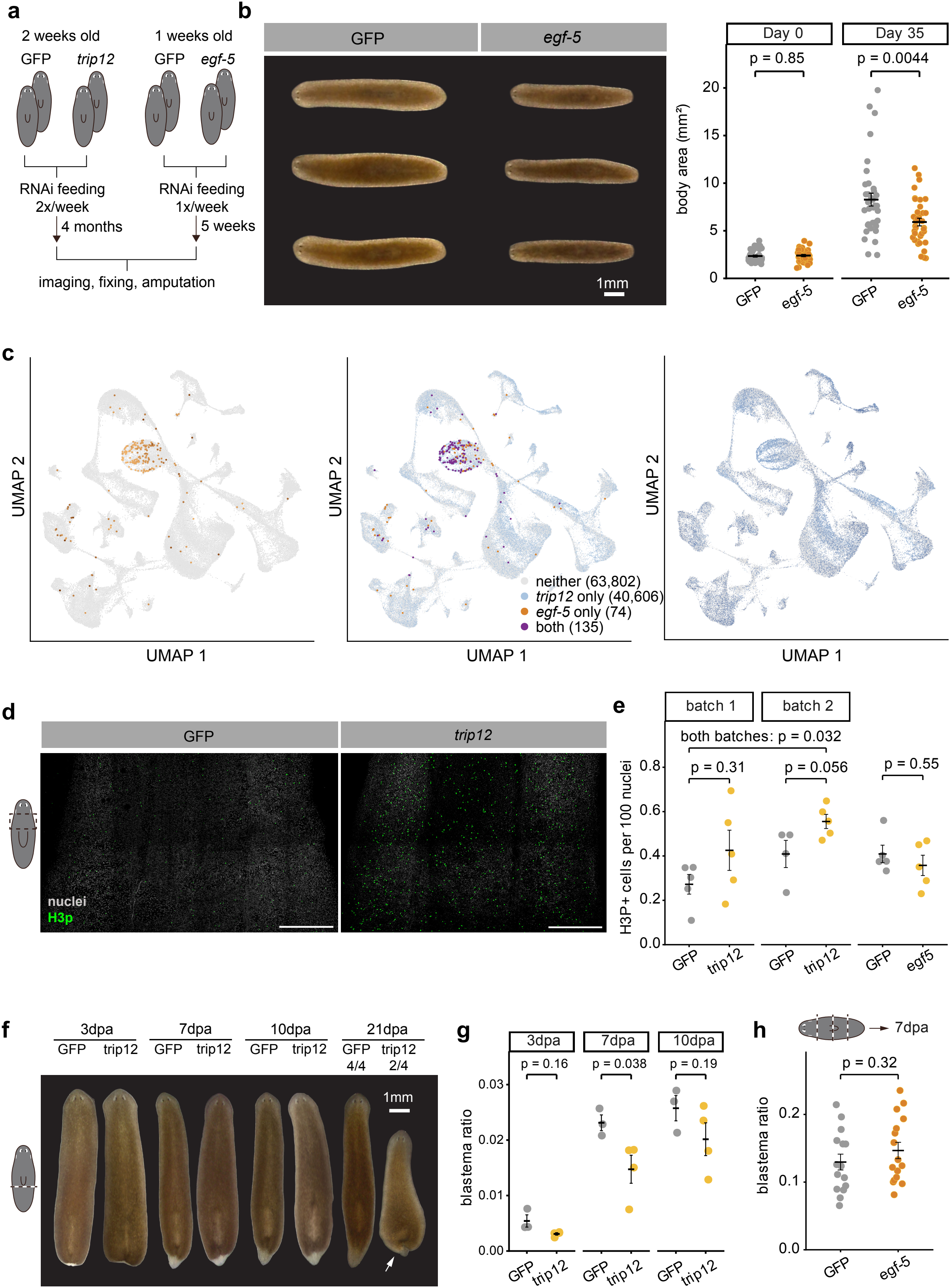
*trip12* knockdown increases mitosis and impairs posterior regeneration independent of *egf-5*. **a** Scheme of *trip12* and *egf-5* RNAi experiments. Feeding of GFP, *trip12* or *egf-5* dsRNA began in one- or two-week-old animals. **b** Representative GFP control and *egf-5* RNAi animals at day 35 (left) and body area at the start of RNAi (day 0) and at day 35 (right) before the last feeding. Scale bar, 1 mm. Two-sided Welch’s t-test on log-transformed body area. Horizontal bars show the mean and error bars the s.e.m. Each dot is one animal. **c** UMAP plots of a published single-cell atlas of sexual *S. mediterranea*^23^ showing *egf-5*^+^ cells (left), *trip12* and *egf-5* co-expression (middle) and *trip12*^+^ cells (right). **d** Representative confocal images of H3P immunostaining in the pre-pharyngeal region of GFP and *trip12* RNAi animals. Scale bar, 500 µm. Images are maximum-intensity projections of 31 sections at 1-µm interval. **e** Mitotic (H3P^+^) cells as a percentage of total nuclei in *trip12* RNAi (left) and *egf-5* RNAi (right) animals. Horizontal bars show the mean and error bars the s.e.m. P values are from two-sided exact Mann-Whitney U tests, unadjusted. Each dot is one animal. **f** Representative images of posterior regeneration after amputation posterior to the pharynx in control and *trip12(RNAi)* animals at 3–21 days post-amputation (dpa). Scale bar, 1 mm. The arrow marks a regressing blastema in a *trip12* RNAi animal. **g** Blastema ratio (blastema area / total fragment area) of control and *trip12(RNAi)* animals at 3, 7 and 10 dpa. Each dot is one animal. Horizontal bars show the mean and error bars the s.e.m. P value from a two-sided Welch t-test. **h** Blastema ratio of the four fragments from GFP control and *egf-5* RNAi animals at 7 dpa. Each dot is one fragment. Horizontal bars show the mean and error bars the s.e.m. P value from a two-sided Welch t-test.

Because the animals were sexually immature at both the start and the end of the experiment, we hypothesized that *egf-5* regulates body size through somatic cells. In the single-cell dataset, *egf-5* is expressed in a small set of neoblasts (209 of 104,617 cells), 64.6% of which also express *trip12* (**Figure 5c**). We therefore asked whether loss of *trip12* or *egf-5* affects stem cell proliferation. Loss of TRIP12 increased the number of H3P-positive cells, as expected from previous studies of *Trip12*-deficient embryonic stem cells and mouse embryos^55,56^ (**Figure 5d-e**). Loss of *egf-5* did not change stem cell proliferation (**Figure 5d-e**). In asexual planarians, *egf-5* is highly expressed in the pharynx, as shown by *in situ* hybridization^52^. In sexual planarians, expression in the pharynx is much weaker, and we observed expression in gland cells of the copulatory apparatus region (**Extended Data Fig. 4**). RNAi cannot separate the putative functions of *egf-5* in stem cells from those in the pharynx of juvenile animals.

We next amputated the animals to ask whether regeneration is defective when *trip12* or *egf-5* expression is reduced. Loss of TRIP12 delayed growth of the posterior blastema at 7 and 10 days post-amputation (**Figure 5f-g**). By day 21, *trip12(RNAi)* animals had failed to regenerate their tails, as reported previously^49^ (**Figure 5f-g**). Loss of *egf-5* did not affect blastema size or posterior regeneration (**Figure 5h**).

Together, these data suggest that *egf-5* mediates the function of TRIP12 in body size regulation, but that TRIP12 also has targets and downstream mechanisms that are independent of *egf-5*.

### TRIP12 regulates body size through intestinal metabolism

Many genes related to the vitelline system are downregulated in *trip12(RNAi)* animals (**Figure 4f-g**). These include progenitor genes (*cpeb1*^57^ and *sp5*) and vitelline genes (*Ferritin*^58^, *Tyrosinase, surfactant b, c-type lectin*^57^). Colorimetric *in situ* hybridization (CISH) also identified new genes (SPRY domain-containing SOCS box protein 2, *spsb2-2* (**Figure 6a**), and F-type lectin, *Fucolectin* (**Extended Data Fig. 4**)) that are expressed in the copulatory apparatus. Because the vitelline system and copulatory apparatus mature late in sexual development, as body size increases, their absence in *trip12(RNAi)* animals is more likely a consequence of small body size, rather than its cause.

**Figure 6.**
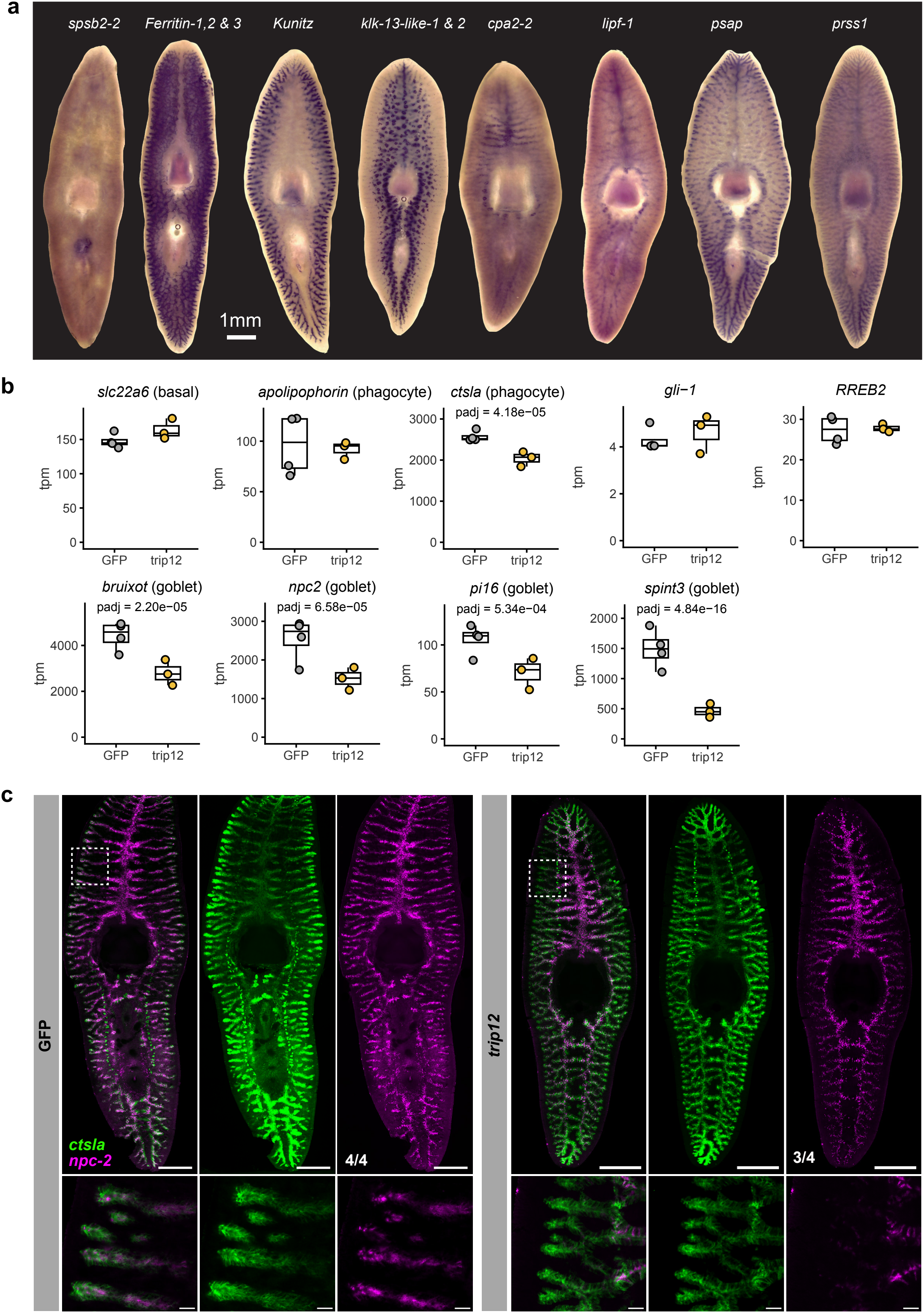
*trip12* knockdown depletes goblet cells from the terminal branches of the intestine. **a** Whole-mount colorimetric ISH of genes downregulated in *trip12* RNAi animals, expressed in reproductive system (*spsb2-2, ferritin*) and intestine (*Kunitz, klk-13-like, cpa2-2, lipf-1, psap, prss1*). Probes for *ferritin-1*, *-2* and *-3*, and for *klk-13-like-1* and *-2* were mixed genes by using shared primers for the gene family. Scale bar, 1mm. **b** Expression of intestinal cell type markers and genes important for goblet cell regeneration (*gli-1*) and maintenance (*RREB2*) in bulk RNA-seq of GFP and *trip12* RNAi animals. Adjusted p-values are shown for DEGs. Two-sided Wald test, Benjamini-Hochberg correction. **c** Double FISH of the phagocyte marker *ctsla* (green) and the goblet cell marker *npc-2* (magenta) in GFP control and *trip12* RNAi animals. Boxed regions are magnified below. Whole-worm images are maximum-intensity projections of 15 sections at 2 µm intervals. Magnified images are single sections. Scale bars, 1 mm (whole animals) and 100 µm (magnified views).

Of the genes downregulated in *trip12(RNAi)* animals, 16% (74/469) are intestine-specific, including genes expressed in basal cells, goblet cells and phagocytes (**Figure 4f-g**). CISH for these genes revealed distinct regional structures in the intestine^59^ (**Figure 6a**). The Kunitz-type serine protease inhibitor gene, *Kunitz,* labels lateral goblet cells, like the *spint3^+^ cells*^59^, whereas the kallikrein-13-like genes, *klk13-like-1&2*, label medial goblet cells, a new finding supported by single-cell sequencing data^23^ (**Extended Data Fig. 5**). The genes encoding carboxypeptidase A2, *cpa2-2*, and gastric triacylglycerol lipase, *lipf-1*, label a different type of medial goblet cell with a more distinctive branching pattern^59^. The genes encoding prosaposin, *psap*, and serine protease 1, *prss1-1*, are expressed in phagocytes^59^. Many of these genes function in metabolism. These data suggest that TRIP12 regulates body size through intestinal metabolism. Downregulation of metabolic genes could reflect either loss of intestinal cell types or reduced metabolic capacity. To distinguish between these possibilities, we first examined the expression of unique markers for basal cells (*i.e.*, *slc22a6*)^59^ and phagocytes (*i.e.*, *apolipoprotein*)^60^ in *trip12(RNAi)* animals. Expression of both genes was unchanged relative to controls, so these cells are still present. The downregulation of metabolic enzymes in basal cells and phagocytes (**Figure 4f-g**, **Figure 6b**, *e.g. ctsla*) therefore reflects reduced metabolic capacity or activity after loss of TRIP12.

The pan-goblet cell marker, *npc2*^59^, is reduced in *trip12(RNAi)* animals (**Figure 6b**), along with other goblet cell enzymes (**Figure 6a-b**). We performed double fluorescence *in situ* hybridization with *npc2* and the phagocyte enzyme, *ctsla*^59^, to visualize the intestine in control and *trip12(RNAi)* animals. *npc2*^+^ lateral goblet cells were lost after *trip12* RNAi, whereas *npc2*^+^ medial goblet cells remained (**Figure 6c**). Loss of *egf-5* did not impact *npc2^+^* goblet cells (**Extended Data Figure 6**). The genes that drive goblet cell differentiation, *gli-1* and *RREB2*^59^, were unchanged (**Figure 6b**). In goblet cells, therefore, loss of *Kunitz* expression probably reflects loss of lateral goblet cells after differentiation, whereas loss of *klk13-like-1&2* probably reflects reduced expression.

Together, our data indicate that TRIP12 has multiple targets in planarians, with stem cells, *egf-5* and intestinal metabolism as the major routes to growth and body size control.

## Discussion

This study established a high-resolution linkage map for the sexual biotype of *Schmidtea mediterranea.* Using this map and a forward genetic approach, we identified naturally occurring variants in *trip12* that cause haploinsufficiency and smaller body size. RNA interference recapitulated this relationship by reducing expression of *trip12*. Some RNAi-treated individuals developed reproductive tissues, but not a complete vitelline system or copulatory apparatus, and most remained much smaller than mature animals. This effect is mediated through several processes, including loss of *egf-5* expression, loss of intestinal digestive enzymes and dysregulation of stem cell dynamics. Knockdown of *egf-5* by RNAi was sufficient to delay growth and reduce body size. Many of the metabolic enzymes downregulated after loss of TRIP12 are expressed in the intestine, and their downregulation reflects either loss of a subset of goblet cells or reduced metabolic capacity and activity across intestinal cell types.

Patients with *TRIP12* loss-of-function mutations were first reported with intellectual disability syndromes, and the condition was later named Clark–Baraitser syndrome after its two discoverers^61^. Although severity varies among patients, haploinsufficiency of *TRIP12* causes global developmental delay with language deficits. Patients often have autistic features and obesity^62–64^. We found no global loss of neuronal cell types in *trip12(RNAi)* planarians, but expression of 23 specific genes, many of which are short and unannotated, was downregulated. Two Kunitz-type serine protease inhibitor genes were again among those reduced in neurons. Short stature has not been reported in *TRIP12*-deficient patients. Their developmental delay, however, may be related to the limited growth and small body size of *trip12(RNAi)* planarians.

The developmental delay of *TRIP12* patients may have several causes. Our results in planarians suggest three possible mechanisms: impaired intestinal function, dysregulated EGF signaling and dysregulated stem cell dynamics. We did not examine stem cell proliferation further in planarians because the mechanism is well established in embryonic stem cells^55,56^. In mice, a homozygous mutation that disrupts *Trip12* caused mid-gestation embryonic lethality with growth arrest; in cultured embryonic stem cells, it decreased population growth but increased the proportion of G2–M cells^55^. TRIP12-depleted stem cells replicate their DNA faster, enter mitosis earlier and accumulate in late prometaphase and metaphase, but their transition from metaphase to anaphase is delayed or fails, which increases cell death and chromosome segregation abnormalities^56^. We observed more metaphase adult stem cells (H3P^+^) in *trip12(RNAi)* animals. Increased stem cell death and genome instability on exit from the cell cycle would explain the paradox of more mitotic cells but a smaller body, because body size depends on stem cell output.

Intestinal pathology has not been examined in *TRIP12* patients. In genome-wide association studies, human *TRIP12* variants are associated with higher body mass index (**Extended Data Table 2**). This association appears opposite to the planarian phenotype. The increased body mass in humans could, however, be a compensatory response to tissue pathology. For example, the hyperphagia or eating disorders reported in *TRIP12* patients^63^ may arise from impaired intestinal digestion and persistent hunger. It will be informative to examine patients with *TRIP12* deficiency for gastrointestinal pathology and malabsorption.

Our work shows that genetic mapping in sexual planarians can uncover new biology that informs human health.

## Methods

### Construction of the mapping population

Worms were maintained in 1× Milli-Q standard planarian water at 20 °C and fed organic cow liver paste once a week. Strains D5 and S2F8 were mated pairwise to produce F1 progeny, which were reared together to sexual maturity. Egg capsules were removed from the F1 population within a week. Hatchlings were pooled and reared as the F2 population. The same group-mating procedure was used to establish a larger F3 population with more recombination events.

### Phenotyping

All worms in the F3 population were phenotyped. Each worm was photographed on a Leica microscope, and body length was measured in ImageJ with an automated script. The measurements of 20 worms were checked manually.

### Genotyping by RAD-seq

Planarian genomic DNA was extracted with the Easy-DNA Kit (Invitrogen), and the DNA concentration of each sample was measured and adjusted. 3RAD libraries were prepared following the published protocol^50^. After quality control, the libraries from three plates were sequenced on an Illumina HiSeq 2500 platform with 150-bp paired-end reads. Reads were aligned to the planarian genome, and SNPs were called with STACKS (version 2.68). After quality control and filtering, 264 F3 worms were successfully genotyped and phenotyped. The two founders were genotyped by whole-genome sequencing, and their SNPs were called following the GATK pipeline. Only SNPs present in the founders were retained.

### Genetic map construction and QTL mapping

From the high-quality genotypes, a high-density genetic map was constructed with the R/qtl package (**Extended Data Table 1**), with the cross type set to bc1f2. R/qtl2^65^ was used to identify significant QTLs. Heritability was estimated with GCTA^66^.

### Candidate gene identification

To identify candidate genes underlying the phenotype, we combined the whole-genome sequencing and RAD-seq data. First, we considered each QTL together with its flanking 500-kb region. Second, we selected genes within this region that carry high-impact variants (frameshift or stop codon). Third, we calculated linkage disequilibrium among SNPs adjacent to the QTL from the population genotype data, which shows how often marker SNPs and candidate causal SNPs occur together. Candidate genes were those with high-impact variants in strong linkage with the top QTL SNPs.

### Crossover identification

To build a high-density crossover (CO) map of the planarian genome, we developed a method that detects genotype switches^67^ against a phased genome^37^. First, we selected variants that are homozygous in S2F8b and whose genotype is consistent with the phased assembly wormbase_h1. Of these, we kept only variants that are heterozygous in D5. Under these conditions, the cross behaves as a backcross and offspring genotypes can be predicted: the genotype of the F1 generation should be 0/0 or 0/1. After a second cross, a stretch of markers with the same genotype (a linkage block) is broken wherever a crossover occurred during meiosis, so a genotype switch marks a crossover at high resolution. In practice, we used allele counts as a proxy for genotype and smoothed sequencing noise with a sliding window of five consecutive SNPs. Genomic regions flanked by different genotypes were taken as CO breakpoints. COs were counted in each worm, and the CO rate along each chromosome was plotted in 1-Mb windows. deepTools version 3.5.6 was used for enrichment analysis across all CO regions and for plotting.

### Allele effect prediction

To identify candidate genes within the QTLs, we used the whole-genome sequencing data to find potentially causative variants. SNPs were called following the GATK pipeline. Briefly, raw sequencing reads from the two founder strains (D5 and S2F8b) were aligned to the planarian h1 genome with bwa (version 0.7.17-r1188), and duplicates were removed from the BAM files with samtools (version 1.18). GATK (version 3.8) HaplotypeCaller was run with the parameter --emitRefConfidence GVCF to produce gVCF files, and GATK CombineGVCFs and GenotypeGVCFs were then used to generate the raw VCFs. After quality control, the high-quality variants were annotated with SnpEff version 5.1d against the genome annotation. Variants annotated as HIGH impact (such as frameshift, stop codon and splice-site variants) were used to select candidate genes.

### Bulk RNA sequencing and analysis

Total RNA was extracted from live planarians starved for 10 days with the Monarch Total RNA Miniprep Kit (NEB, #T2010S) according to the manufacturer’s instructions. RNA integrity was assessed on a TapeStation, and all samples had an RNA integrity number (RIN) above 9.5. RNA sequencing libraries were prepared with poly(A) selection and the NEB Ultra II Directional kit. Libraries were sequenced on an Illumina Nova-seq S plus as 2 × 150 bp paired-end reads.

Read quality was checked with FastQC (v0.11.8), and reads were aligned with STAR (version 2.7.11b). The STAR index was built from the phased sexual planarian genome assembly schMedS3_h1 with the parameters --sjdbGTFfile ssm.gtf --sjdbOverhang 149. STAR was then run with the options --readFilesCommand zcat --outSAMtype BAM SortedByCoordinate. Raw gene counts were obtained with featureCounts (version 2.0.8), counting exonic reads only and excluding multi-mapped reads. Counts were converted to transcripts per million (TPM) for visualization. Differential expression analysis was performed with DESeq2 (v1.46.0) using a two-sided Wald test with Benjamini–Hochberg (BH) correction for multiple testing, and genes with adjusted p-value < 0.05 and |log2FoldChange| > 1 were identified as differentially expressed genes (DEGs). PCA was performed on the 5,000 most variable genes. DEGs were assigned to cell types using a published single-cell atlas of sexual *S. mediterranea*^23^.

### Identification of EGFR pathway genes

Sequences of the *S. mediterranea* EGF ligand and EGF receptor genes described previously^52^ were retrieved from NCBI using the accession numbers reported in the study. Each sequence was searched with BLAST (e-value < 1 × 10^−5^) against the predicted coding sequences of our in-house gene annotation of the schMedS3_h1 assembly^37^, and the top hit was assigned as the corresponding gene.

### Gene cloning and RNA interference

Gene fragments were amplified by PCR with primers listed in **Extended Data Table 3**. Amplicons were inserted into the pPR-T4P vector by Gibson Assembly (Gibson Assembly Master Mix, NEB, #E2611S), and clone identity was verified by Sanger sequencing. Templates carrying T7 promoters were amplified by PCR from the verified clones, and double-stranded RNA (dsRNA) was synthesized *in vitro* with the HiScribe T7 Quick High Yield RNA Synthesis Kit (NEB, E2050L), treated with DNase I and purified with the Monarch RNA Cleanup Kit (NEB, T2050L). RNAi food was prepared by mixing dsRNA into liver paste at 100 ng/μL. Control dsRNA targeting GFP was prepared in the same way. Animals were fed RNAi food twice a week for the number of feedings indicated in the figures or legends.

### In situ hybridization and immunofluorescence

Animals were fixed with the Nitric Acid/Formic Acid (NAFA) method^68^. Colorimetric and fluorescent *in situ* hybridization were performed as previously described^69^ with modifications for large sexual planarians^70^. For immunofluorescence after FISH, animals were incubated with an anti-phospho-Histone H3 (Ser10) antibody (Sigma-Aldrich, #05-806), followed by a secondary antibody (Abcam, ab150113). Nuclei were counterstained with Hoechst 33342.

### Regeneration assays

Animals were amputated posterior to the pharynx as described previously^49^, and regeneration was followed in control and *trip12(RNAi)* animals. Control and *egf-5(RNAi)* animals were cut into four fragments. Regeneration was imaged at the time points indicated in the figures, and the blastema ratio was calculated as the unpigmented blastema area divided by the total fragment area, both measured in Fiji.

### Imaging and data acquisition

Live animals and regeneration assays were imaged on a Leica S9i stereomicroscope with the Leica Application Suite (LAS X). Confocal images of colorimetric, FISH, and IF samples were taken on a Nikon AX confocal microscope. Image analysis and quantification were performed using Imaris (v10.0.0, Oxford Instruments) or Fiji (version 2.9.0/1.54d). For H3P quantification, the trunk region was imaged with a 20× objective as a z-stack of 31 sections at 1-µm intervals (30 µm total depth). H3P^+^ cells were counted in 3D using Imaris and expressed as a percentage of nuclei.

## Acknowledgements

We thank Drs. Alejandro Sánchez Alvarado and Leonid Kruglyak for their generous support of this project. We thank Dr. Ryan S. King for his help in developing the *in situ* protocol. We thank Gudmunda Gisladottir for her assistance in experiments. We observed the Global Code of Conduct for Research in this publication. This research was supported by the Glenn Foundation for Medical Research, grant number 0423 from the Global Consortium for Reproductive Longevity & Equality, AFAR, The Pew Charitable Trusts and the National Institute on Aging (NIA) of the National Institutes of Health under award numbers DP2AG093207 and R21AG084959 (to L.G.). The content is solely the responsibility of the authors and does not necessarily represent the official views of the National Institutes of Health or other funding agencies. The funders had no role in study design, data collection and analysis, decision to publish or preparation of the paper. Claude (Anthropic) was used to improve the clarity of the text and to assist with data visualization.

## Author contributions

**Xinghua Li, Kazuki Hachiya, Xiaoting Dai**: Conceptualization; Data curation; Formal analysis; Validation; Investigation; Visualization; Methodology; Writing—original draft; Writing—review and editing. **Madeline Dawson, Alexander Kesin, Clarice Chui, Emily Warda**: Data curation; Formal analysis. **Longhua Guo**: Conceptualization; Resources; Supervision; Funding acquisition; Investigation; Visualization; Writing—original draft; Writing—review and editing.

## Data Availability

The whole-genome resequencing data and RAD-seq raw reads have been deposited in the NCBI BioProject database under accession number PRJNA1563029.

---

**Extended Data Figure 1.**
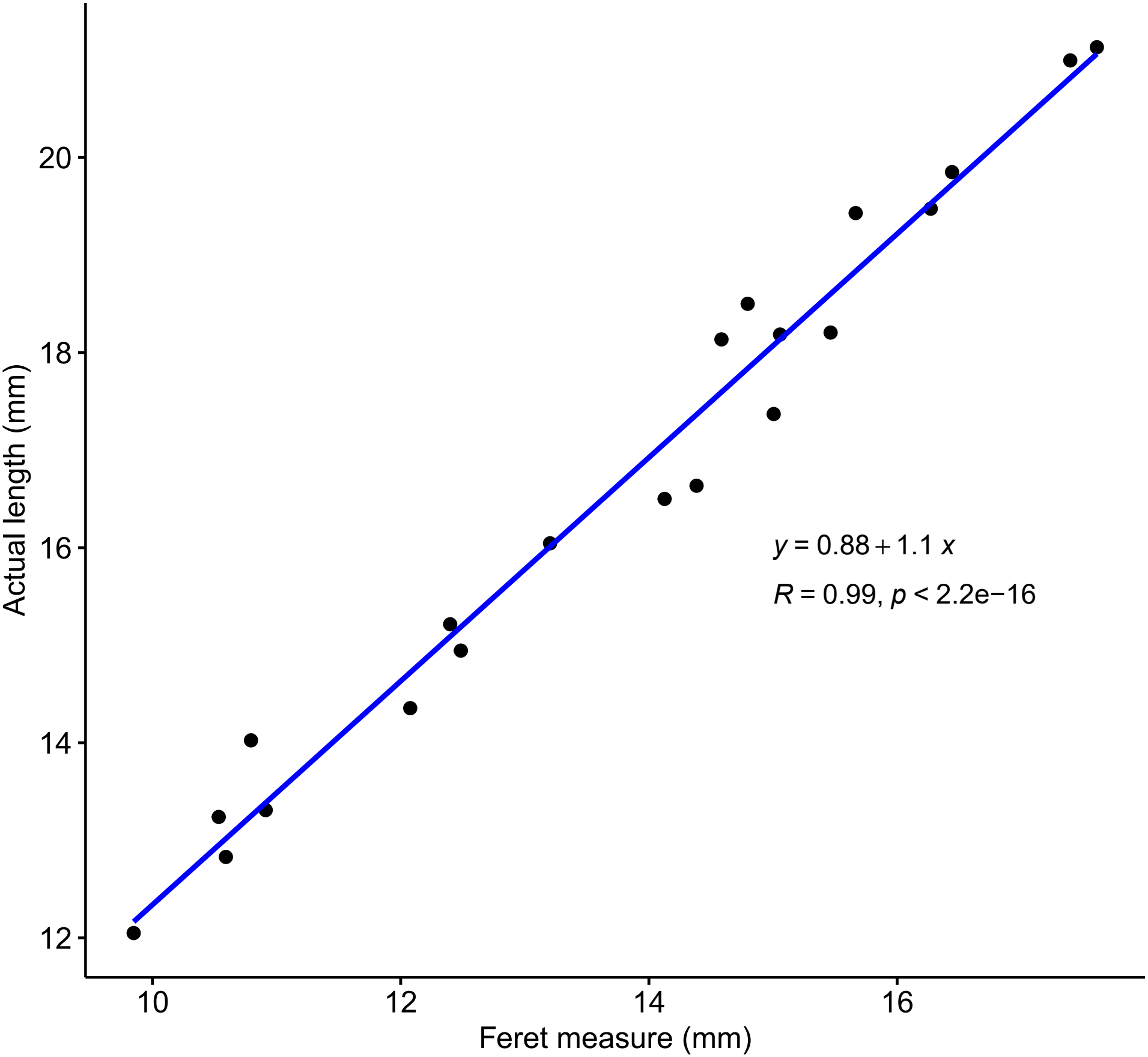
Comparison of automated body length measurement and manual measurement. Linear regression between automatic measurement with the Ferret method and manual measurement in Fiji. Data from 21 randomly selected individuals.

**Extended Data Figure 2.**
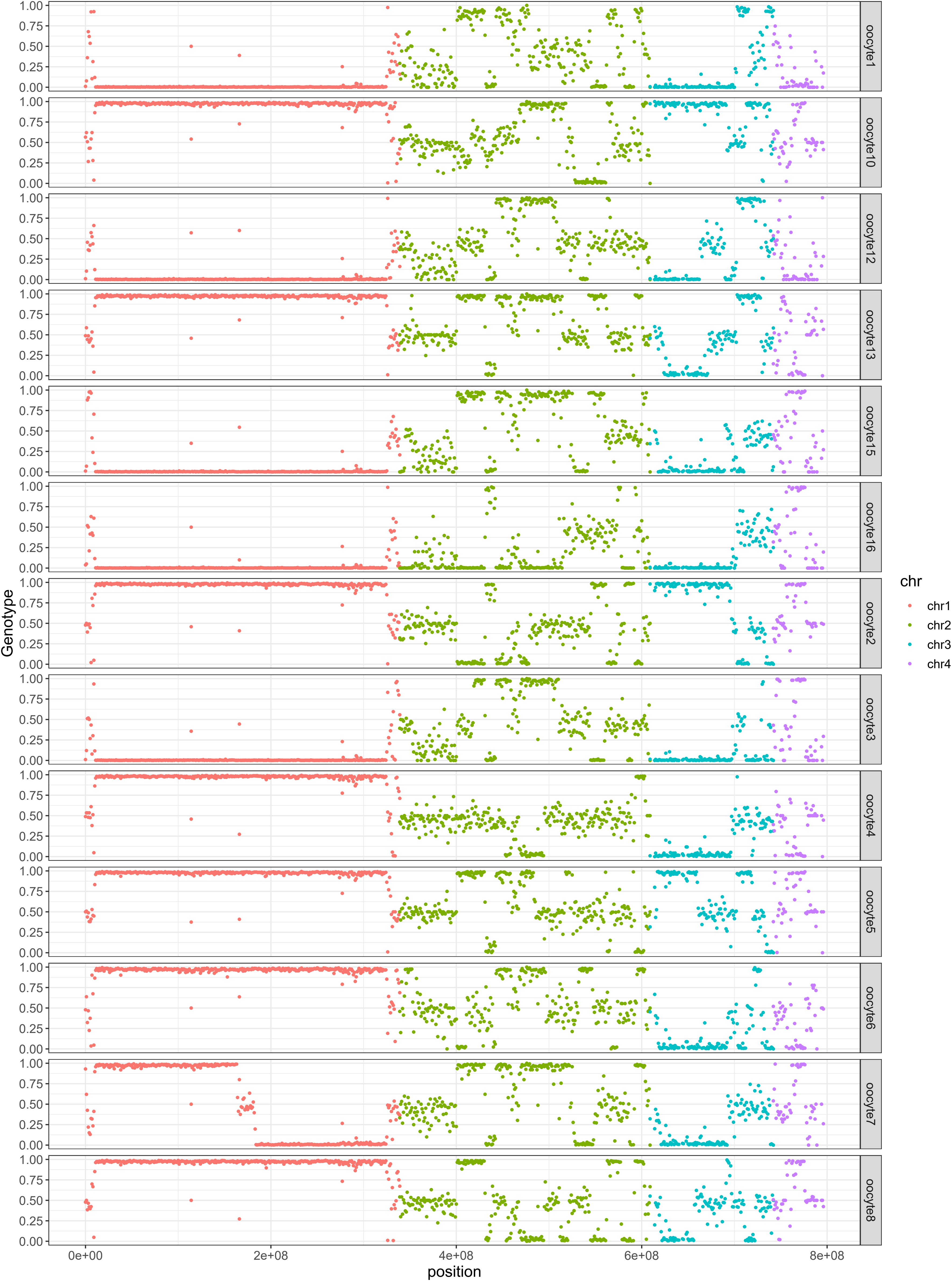
Recombination in oocytes by whole genome sequencing. Data from previous work^18,22,36^ was reanalyzed with the phased genome assembly to show a complete recombination landscape of all 13 single oocytes sequenced with whole genome amplification. Three oocytes were used to show PAR regions at ends of chromosome 1^22^.

**Extended Data Figure 3.**
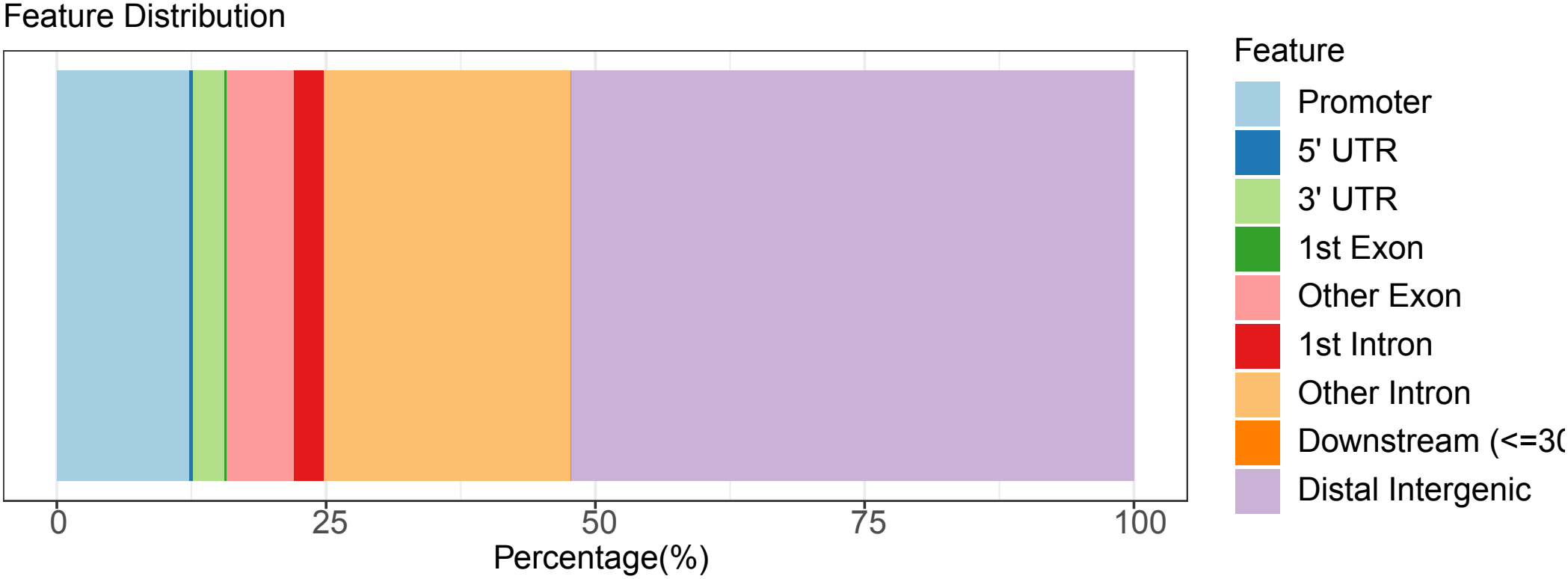
Distribution of crossovers in the genome of *S. mediterranea*. Allele ratios were measured for bi-allelic variants. Reference haplotype = 0. Alternative haplotype = 1.

**Extended Data Figure 4.**
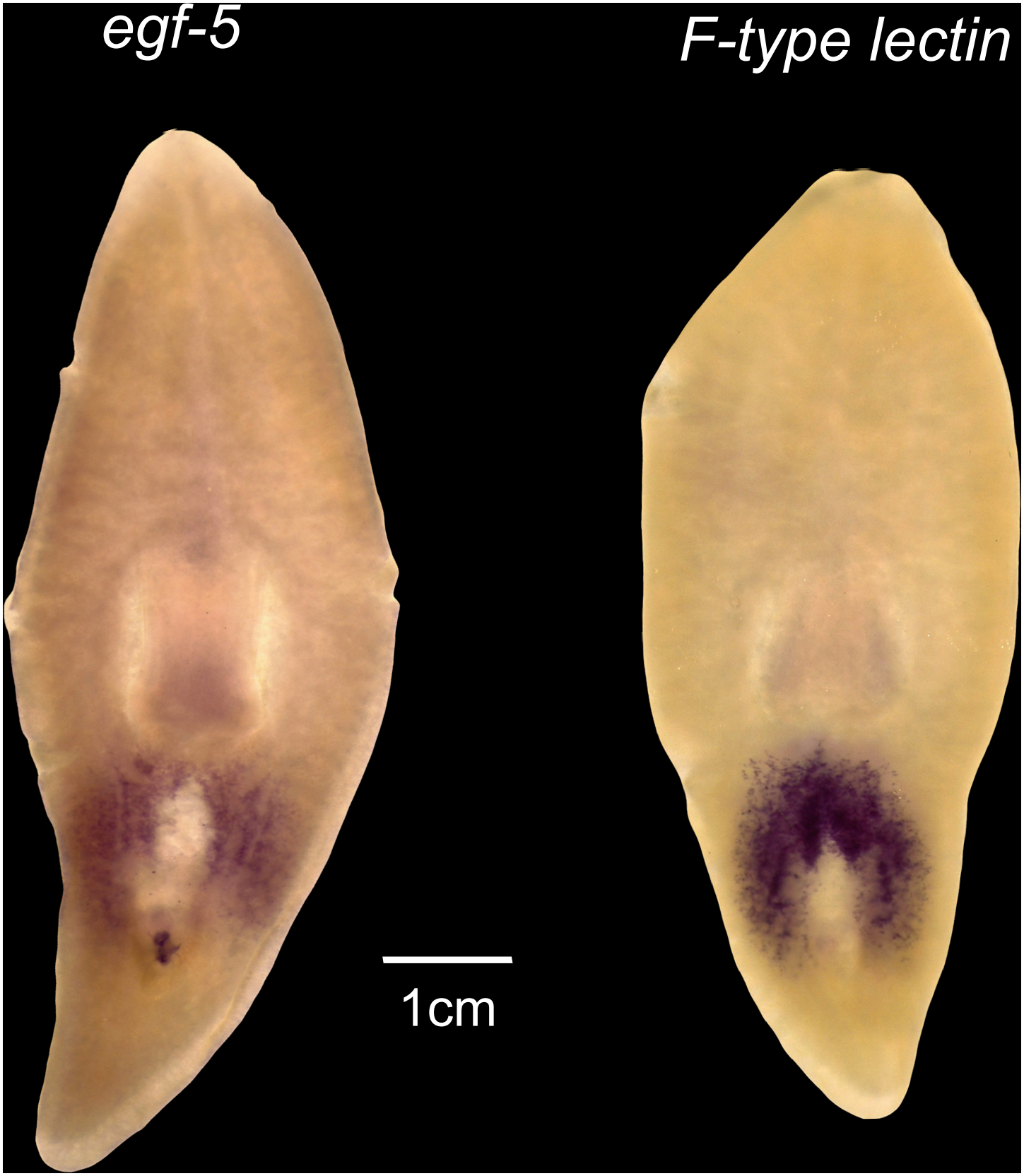
Expression of *egf-5* and *F-type lectin* in sexual planarians. Colorimetric *in situ* hybridization of whole animals. Sexually mature. The gene *egf-5* is highly expressed in both glands around copulatory organs, and the penis papilla. Both genes are among the highly downregulated genes after loss of TRIP12.

**Extended Data Figure 5.**
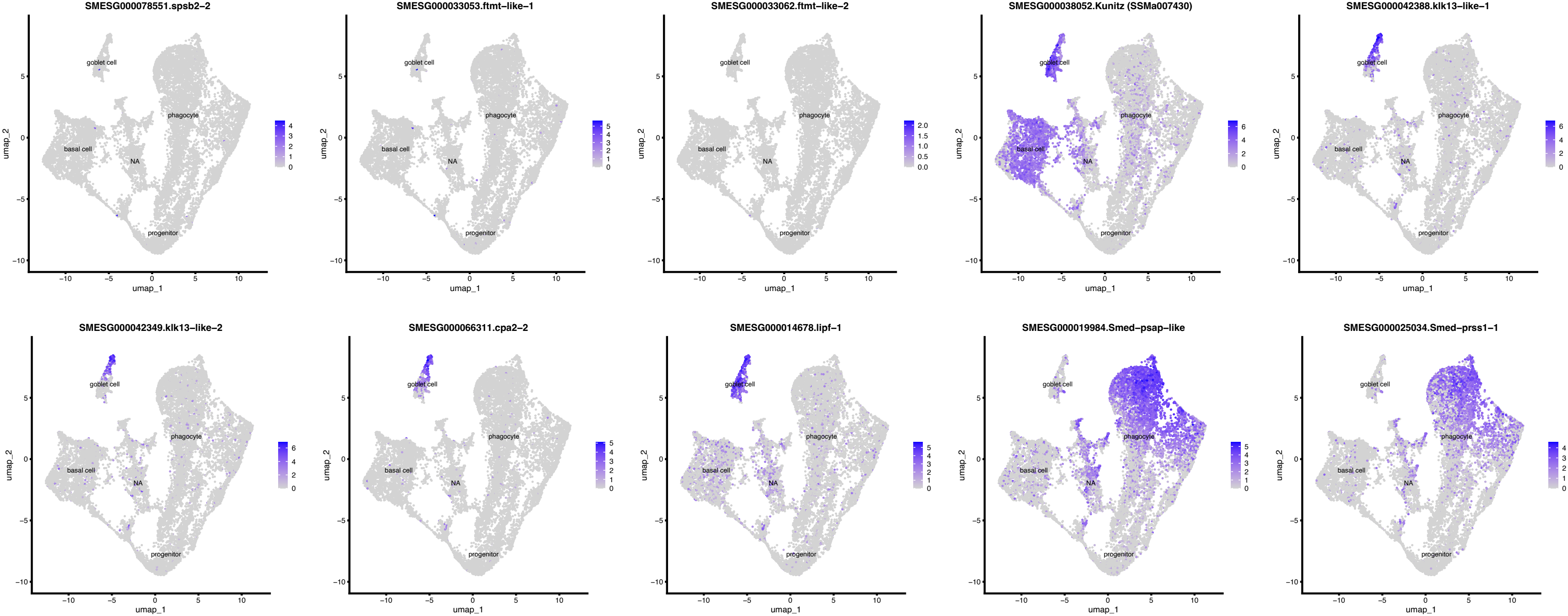
Expression of intestine genes in single cell dataset. UMAP plots showing expression of the genes in Fig. 6a across intestinal cell types in the 10x single cell dataset^23^, including progenitors, phagocytes, basal cells, and goblet cells.

**Extended Data Figure 6.**
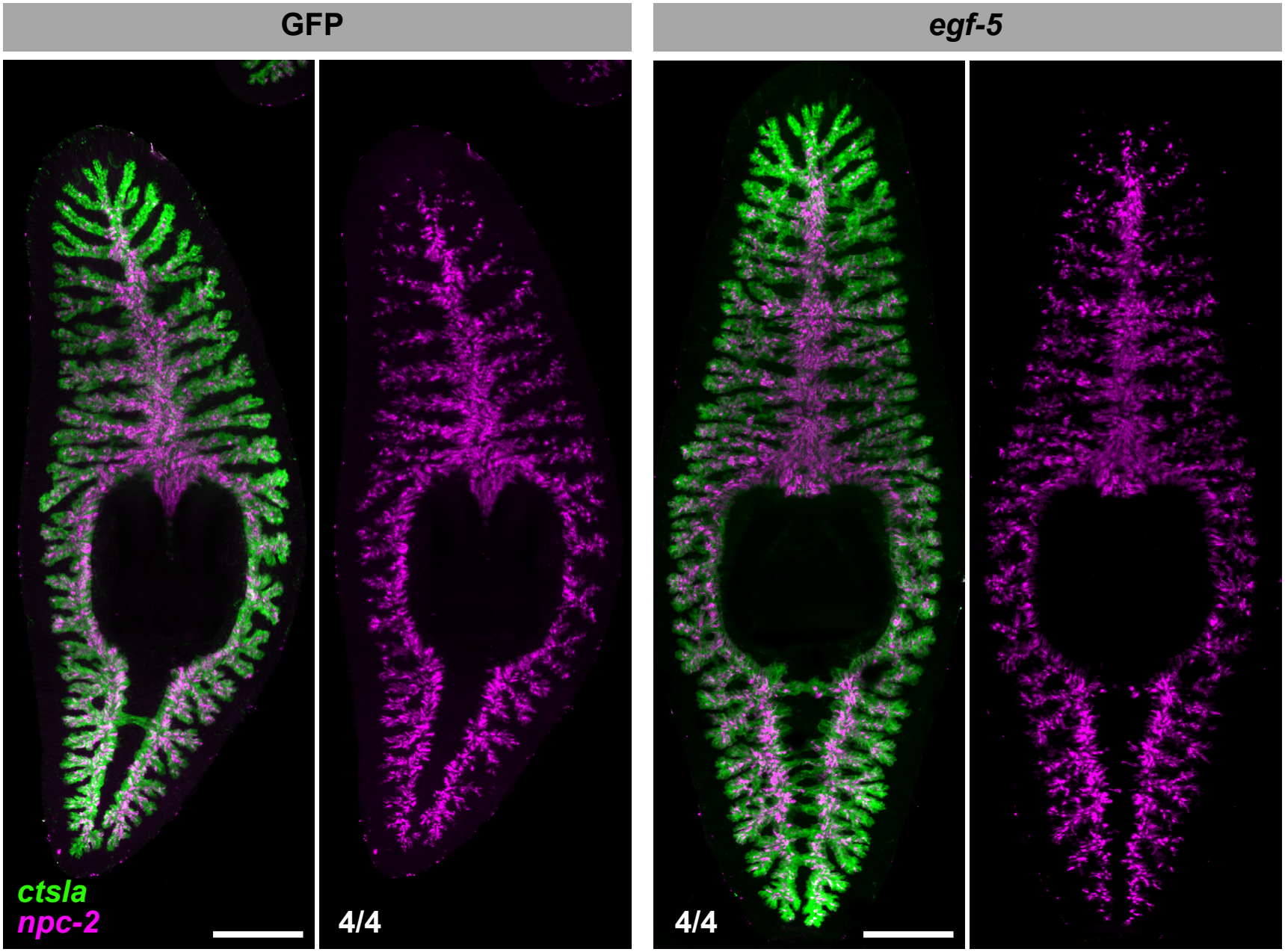
Expression of intestine genes in *egf-5(RNAi)* animals. Double FISH of the phagocyte marker *ctsla* (green) and the goblet cell marker *npc-2* (magenta) in GFP control and *egf-5* RNAi animals. Images are maximum-intensity projections of 15 sections at 2 µm intervals. Scale bar, 500 µm. The intestine cells (*npc2^+^* goblet cells and *ctsla^+^* phagocytes) were not affected by egf-5 RNAi.

**Extended Data Table 1 Genetic Map and Significant body size QTLs**

**Extended Data Table 2 Genome wide association analysis of body mass index in humans and identified TRIP12 variants**

**Extended Data Table 3 Primers used in the current study and full sequence of the longest TRIP12 isoform**

